# Volume EM imaging across tissue, cellular, and sub-cellular scales reveals differences in lamellar body ultrastructure between normal and neoplastic mouse lung

**DOI:** 10.64898/2026.12.01.770292

**Authors:** Melissa R. Mikolaj, Chris Dell, Adam Harned, Yan Jiong, Swati Choksi, Zheng-Gang Liu, Kedar Narayan

**Affiliations:** CCR Volume Electron Microscopy (CVEM), National Cancer Institute (NCI), National Institutes of Health (NIH), Bethesda, MD 20892, USA; Cancer Research Technology Program, Frederick National Laboratory for Cancer Research, Frederick, MD 21702, USA; Laboratory of Immune Cell Biology, Center for Cancer Research, National Cancer Institute, National Institutes of Health, 37 Convent Dr., Bethesda, MD, 20892, USA

**Author notes:** (K.N.); (A.H.).

## Abstract

Lamellar bodies (LBs) are specialized lysosome-related organelles that store and secrete pulmonary surfactant in lung alveoli, yet their ultrastructural organization across tissue, cellular, and sub-cellular scales remains incompletely defined. Here, we integrate multiscale electron microscopy to characterize LBs in healthy and neoplastic mouse lung prepared using a single sample preparation protocol. Large-area 2D SEM array tomography (AT) enabled per-cell quantification and comparisons of LB abundance, size, and shape. 3D imaging of healthy and tumor alveolar type II (AT2) cells by focused ion beam scanning electron microscopy (FIB-SEM) followed by segmentation of LBs and LB precursors permitted organelle classification, 3D morphometrics, and intracellular distribution. Electron tomography further resolved membrane architectures and individual LB contacts. These complementary studies thus link tissue-scale remodeling to cell-level changes in morphology to organellar membrane organization in LBs; together, they reveal intriguing alterations in LBs and LB maturation in AT2 cells associated with lung tumors. This multiscale framework and quantitative analysis of LB ultrastructure reveal insights beyond “representative EM images” and lays the foundation for a generalizable approach for studying membrane-rich organelles *in situ*.

## INTRODUCTION

Lung alveolar type II (AT2) cells are a morphologically distinct population of alveolar epithelial cells, identifiable by their characteristic content of lamellar bodies (LBs) (Mason, 2006). Making up approximately 5% of alveolar cells, AT2 cells are progenitor cells that can proliferate to generate daughter AT2 cells or can transdifferentiate into alveolar type I cells (Barkauskas et al., 2013; Fehrenbach, 2001; Liao and Li, 2020; Mason, 2006). This dual identity as both secretory and progenitor cells makes AT2 cells critical for maintaining lung homeostasis and positions them as a key cell type for studying the relationship between organelle structure and cellular state. AT2 cells are also the predominant cell of origin for lung adenocarcinoma (LUAD), a subtype of non-small cell lung cancer that frequently arises from SPC-positive AT2 cells (Lin et al., 2012; Sainz De Aja et al., 2021), including in K-Ras-driven mouse models such as the one examined here. Given the centrality of LBs in AT2 cells and the role of these cells in LUAD, we sought to examine potential alterations in LB ultrastructure in AT2-derived tumor cells compared with normal lung AT2 cells, which has not been previously examined.

LBs are lysosome-related surfactant storage and secretion organelles characterized by many lipid sheets within a limiting outer membrane (Schmitz and Muller, 1991; Vanhecke et al., 2025a; Whitsett et al., 2015). Prior to reaching their mature, fully-packed form, LBs are thought to arise from precursor organelles, including multivesicular bodies (MVBs) and intermediate composite bodies (CBs) containing partially organized membrane material (Andreeva et al., 2007; Chevalier and Collet, 1972; Stahlman et al., 2000; Weaver et al., 2002). These multilamellar sheets are composed primarily of phospholipids (such as dipalmitoyl phosphatidylcholine) and surfactant specific proteins (Schmitz and Muller, 1991; Whitsett, 2017). When required by the cell, LBs expel their contents into the alveolar space to become pulmonary surfactant, which lowers surface tension at the air-water interface of alveoli, enabling oxygen exchange (Dietl and Frick, 2021; Lopez-Rodriguez et al., 2016a; Pérez-Gil, 2008; Whitsett, 2017). LBs are also involved in surfactant recycling (Chinoy et al., 1994; Fisher et al., 1991). However, much of what is known about LB structure comes from a narrow set of observations, leaving several structural questions unresolved.

While the mature, fully-packed form of LBs is well described, the CBs from which LBs progress during biogenesis and maturation remain incompletely mapped, particularly within intact tissue, and existing descriptions are largely qualitative and drawn from isolated observations rather than systematic ultrastructural mapping. Similar multilamellar organelles in keratinocytes have been proposed to form a continuous membrane network with the trans-Golgi network rather than closed, isolated structures (Den Hollander et al., 2016; Leprince and Simon, 2025; Norlén, 2001), raising the question of whether pulmonary LBs share this architecture. Quantitative morphometric data on LBs, such as size, number, or classification of intermediates, are likewise limited and derive primarily from qualitative or semi-quantitative assessments rather than systematic measurements. Recent work has begun applying AI-based quantification of LB number and distribution in organoid models (Guecamburu et al., 2026), but comparable quantitative data are lacking for native tissue, particularly for differences between normal and tumor-derived AT2 cells. Together, these gaps call for an approach capable of both resolving LB ultrastructure in 3D and systematically quantifying it across normal and tumor lung tissue – a question well suited to volume EM (vEM). However, two technological hurdles that remain: first, no single vEM strategy can adequately bridge the large volume, and resolution scales this question demands, and second, generating segmentations of sufficient numbers of LBs and related features from these data can be very slow if done manually.

Here, we applied three room-temperature electron microscopy approaches that differ not only in resolution but in dimensionality. We first established a tissue sample preparation protocol compatible with three vEM methods: SEM array tomography, FIB-SEM, and TEM electron tomography. Array tomography (AT), as applied here, generates a single large tiled image of a tissue section, providing high-resolution, large-area 2D context but no volumetric information. FIB-SEM iteratively mills and images a tissue block face with a focused ion beam, yielding 3D cellular volumes at near-isotropic resolution. Electron tomography (ET) reconstructs a 3D volume from a tilt series acquired from a single section, offering the finest resolution of the three methods but over a comparatively small sub-cellular volume. Applying all three to the same tissue preparation allows LB structure to be studied across scales, resolutions, and dimensionality (2D vs. 3D), with direct, statistically robust comparisons where possible. The limitations inherent to each method motivate the combined, multiscale approach used here. To quantify LBs and their precursors across both tissue conditions from these large, information-rich datasets, we trained and applied deep learning-based segmentation models tailored to each modality, enabling efficient, unbiased segmentation and downstream morphometric quantification. By combining AI-based segmentation and computational analyses with these complementary imaging methods, we now can provide a more comprehensive, multiscale, and multi-dimensional view of LB structure and maturation within the context of healthy versus tumor lung tissue.

## RESULTS

### A common sample preparation protocol for multi-modal vEM imaging of lung and lung tumor tissue

Ultrastructural studies typically use small sample volumes, which is suitable for studies – especially in the clinic – where sample availability is often limiting (Kievits et al., 2022; Laue, 2025). With this in mind, we aimed to interrogate the same biological samples using multiple vEM approaches: AT, FIB-SEM and ET. Because each technique generates signal differently, each has slightly different optimal sample and specimen preparation requirements. To reconcile these differences, we tested three sample preparation protocols (Os/UA, redOS/PG/Os, and redOs/UA; see Methods for details) on lung tumors excised from 16-week-old K-Ras LA2+ mice. Lung tumors were cut to approximately 1 mm^3^ before beginning EM sample preparation. Sample preparations were judged by three criteria: staining quality, sectioning and sample artifacts (assessed via TEM), and sample conductivity/stability (via FIB-SEM). For staining quality, LB membranes had to be intact, and mitochondrial cristae, ER membranes, and nuclear heterochromatin had to be clearly resolved/visible and well preserved.

While every protocol produced sufficient staining contrast to avoid on-grid post-staining – an otherwise critical requirement for some vEM approaches – our standard TEM protocol (Os/UA) showed more extraction in ER membranes and LB membrane collapse (**Figure 1A**, left arrowheads). The redOs/PG/Os protocol showed slightly less distinct mitochondrial cristae, and some LBs had more wrinkled lipid sheets (**Figure 1A**, middle). The redOs/UA protocol showed good contrast for all organelles examined (**Figure 1A**, right). The subjective scoring of each staining criterion is summarized in **Table S1**. We also found that the Os/UA protocol showed beam damage artifacts under the ion and electron beams at standard beam landing energies and currents during FIB-SEM acquisition (data not shown). A possible factor was the lack of lead aspartate in this protocol, which has been shown to increase conductivity and prevent charging during SEM imaging (Genoud et al., 2018). The other two preparations, which included lead aspartate, were stable under the FIB-SEM imaging conditions. Ultimately, the redOs/UA protocol was selected because it showed the best preservation and contrast for the organelles of interest, tolerated the electron beam across all three imaging modalities with minimal artefacts (**Figure 1A,B**), and was quicker and used fewer reagents. All subsequent samples were prepared according to the schema in **Figure 1C** to facilitate comparison of lung and lung tumor tissue at multiple spatial scales.

**Figure 1.**
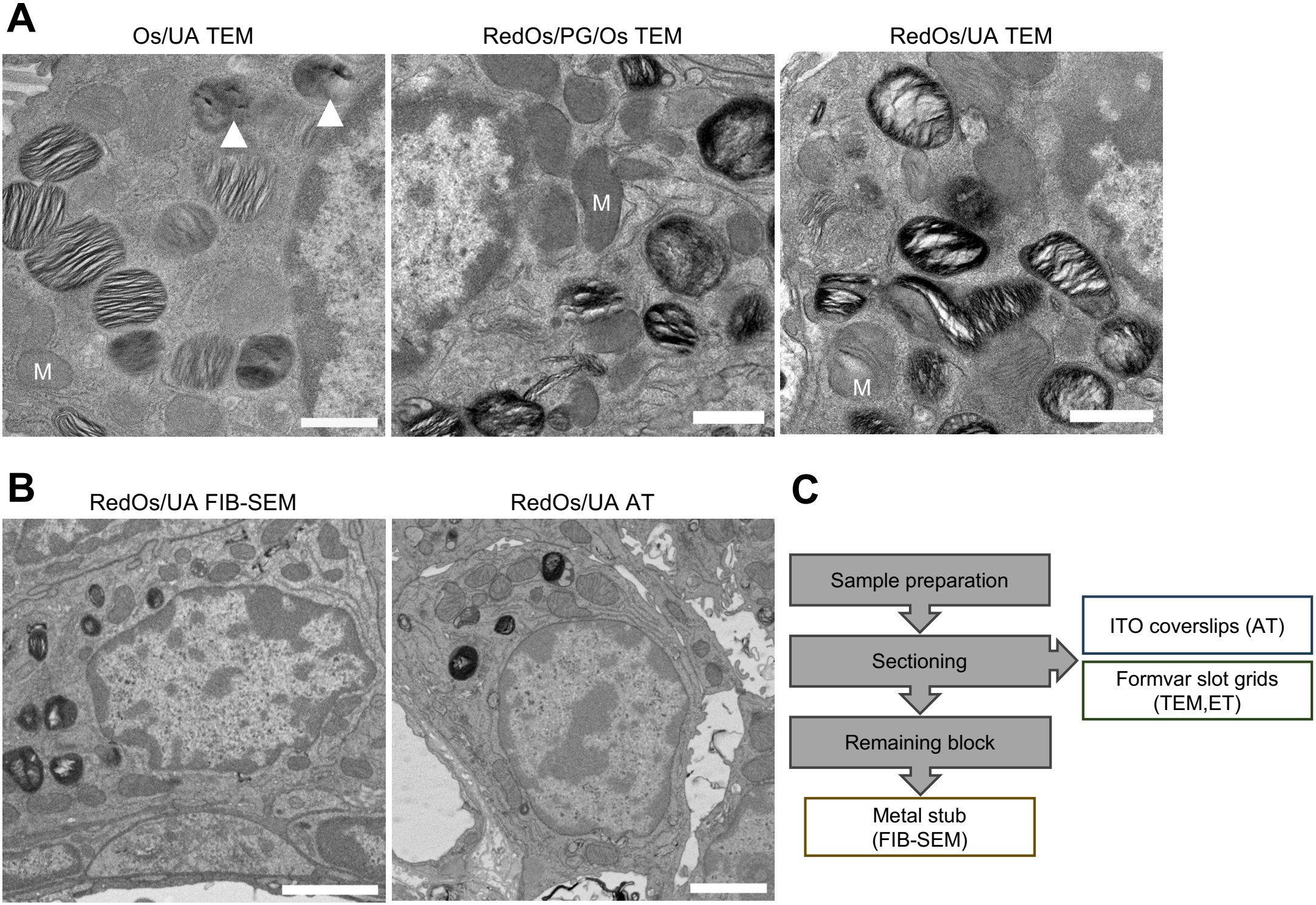
Comparison of sample preparation protocols for imaging using different vEM modalities. (A) Representative TEM images of alveolar type II (AT2) cells from lung tissue prepared using single step osmication and *en bloc* staining (Os/UA), layered osmium staining with a pyrogallol crosslinker (RedOs/PG/Os), and reduced osmium staining with extended uranyl acetate incubation (RedOs/UA). Arrows indicate LBs that showed membrane collapse. M: mitochondria. Scale bars: 1 µm. (B) Representative images from focused-ion beam scanning electron microscopy (FIB-SEM, left) and large-area array tomography (AT, right) datasets of lung tissue prepared by the RedOs/UA protocol. Scale bars: 2 µm. (C) Schematic of the experimental workflow. Following sample preparation, sample resin blocks were sectioned for both array tomography (100 nm sections) and TEM or electron tomography (200 – 300 nm sections). Remaining resin blocks were then prepared for FIB-SEM by mounting onto a metal stub, silver painting the edges for conductivity, and carbon-coating the surface.

### Large-area SEM array tomography enables organelle-level observations at tissue-level scales

Following sample preparation with the redOs/UA protocol, we carried out large-area AT to examine ultrastructural differences between lung and tumor tissue. Advances in SEM beam control now permit tiling of large fields-of-view (FOVs) into high-detail 2D image mosaics, enabling analysis of organelles such as lamellar bodies (LBs) within their tissue-level context. Imaged areas were roughly 0.2 x 0.2 mm for tumor samples and approximately 0.5 x 0.35 mm for lung samples, acquired at 10 nm/pixel. Healthy lung samples required larger ROIs to compensate for the empty spaces of alveolar sacs, which were absent in the tumor sample. Alveolar type II (AT2) cells, red blood cells, endothelial cells, and some alveolar type I (AT1) cells were readily identifiable in the AT images (**Figure 2A,B**). AT2 cells were identified by the presence of LBs (Ruaro et al., 2021; Sun et al., 2022; Vanhecke et al., 2025b) and represented the majority of cells in tumors (**Figure 2B**). To aid analysis of AT2 cells and their organelles, all AT2 cells in the images were manually segmented using tools in the open-source software napari (Chiu et al., 2022). These instance segmentations showed that, as expected, AT2 cells occupied a dramatically larger area in tumor than in healthy lung (59% vs. 2%, respectively; **Table S2**).

**Figure 2.**
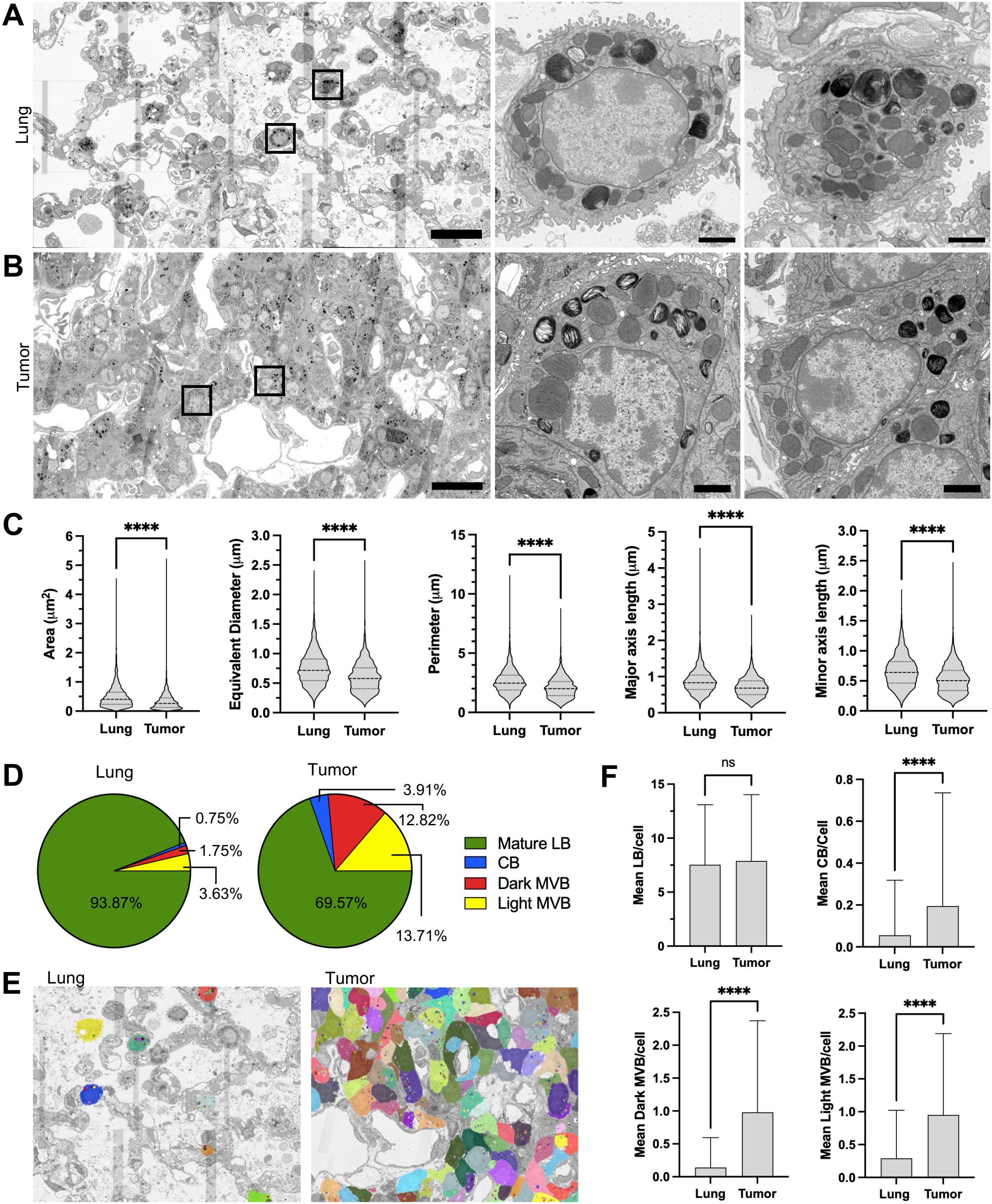
Quantification of population- and per-cell-level 2D morphometrics of LBs and precursors in healthy lung and lung tumor tissue from large-area SEM array tomography. (A) Stitched mosaic of 2D image tiles from healthy mouse lung acquired at 10 nm pixel sampling (left, scale bar: 40 µm) and zoomed-in images of representative AT2 cells from boxed regions (right, scale bar: 1.5 µm). (B) Stitched mosaic (left) and representative AT2 cells (right) from mouse lung tumor. Scale bars as above. (C) Population statistics of lamellar bodies (LBs) segmented from lung and tumor datasets: area, equivalent diameter, perimeter, major axis length, and minor axis length (lung LBs n = 2720; tumor LBs n = 3638). (D) Percent distribution of darkly staining multivesicular bodies (MVBs), lightly staining MVBs, intermediate morphology lamellar or composite bodies (CBs), and mature LBs in lung and tumor datasets. (E) Manually segmented AT2 cells from mouse lung tissue or tumor tissue. Segmentations of LBs can also be observed. (F) Quantification of per-cell counts of LBs, CBs, dark MVBs, and light MVBs (lung n = 361 cells; tumor n = 385 cells). *, *p* < 0.05; **, *p* < 0.01; ***, *p* < 0.001; ****, *p* < 0.0001; n.s., not significant.

Next, to determine whether LB ultrastructure differs between AT2 cells in lung and tumor, LBs were segmented using a deep learning model trained on these and related data (Bhardwaj et al., 2026). LBs were defined as structures bounded by a single limiting membrane, containing concentric or parallel membrane sheets and no internal vesicles (**Figure 2A,B**), consistent with previous studies (Dillard et al., 2020; Klein et al., 2021; Vanhecke et al., 2025b). Training patches for the model were generated from all datasets collected by AT, and the model was finetuned from the MitoNet model included in the napari plugin empanada (Conrad and Narayan, 2023). Most LBs were correctly identified and segmented, but some manual cleanup was necessary (see Materials and Methods). To characterize LB morphology, we quantified 2D shape parameters, including area and aspect ratio, for all segmented LBs (lung n = 2720, tumor n = 3638). Lung LBs were significantly larger than tumor LBs across multiple size parameters, including area, equivalent diameter, perimeter, and major and minor axis length (p < 0.001 for all comparisons; **Figure 2C**). In addition to size differences, lung LBs exhibited a more regular, circular morphology compared to tumor LBs: lung LBs showed significantly higher solidity (ratio of an object’s area/object’s convex hull area) and roundness (also known as form factor; 4A/[π(L_maj_)^2^]; L_maj_ = major axis length), alongside significantly lower eccentricity (how much a region’s fitted ellipse is stretched compared to a circle), and aspect ratio (ratio of the length of the major axis versus the minor axis; p <0.001 for all comparisons; **Figure S1**). Together, these results indicate that lung LBs are both larger and more uniform in shape than tumor LBs, which were smaller, more elongated, and more morphologically irregular.

To determine whether the abundance and/or proportion of putative LB precursors differ between lung and tumor, we manually classified and mapped three precursor populations in AT images using point objects in napari. We clarify that these organelles are considered precursors in the accepted LB maturation pathway (Lopez-Rodriguez et al., 2016b; Miller, 2017; Stahlman et al., 2000; Voorhout et al., 1992; Weaver et al., 2002), but the static snapshots captured in these experiments cannot rule out that some structures may be intermediates during an as-yet poorly defined LB recycling pathway. Multivesicular bodies (MVBs) are endosomal membrane-bound organelles containing numerous intraluminal vesicles (ILVs) and are thought to be an intermediate stage of surfactant material packaging before its release from mature LBs to the extracellular space (Stahlman et al., 2000; Voorhout et al., 1992; Weaver et al., 2002). We further subdivided MVBs into those with dark backgrounds (i.e., compartments with more heavily stained non-membranous components) and light backgrounds (less heavily stained) (**Figure S2A**). While determinants of MVB staining intensity are unclear, we speculate that staining differences could arise from several compositional factors, such as maturation state, cargo composition, and ILV packing. Additionally, intermediate morphology LBs, termed composite bodies (CBs) (Dillard et al., 2020; Stahlman et al., 2000; Weaver et al., 2002), were mapped and defined by the following criteria: at least one region of organized, parallel membrane sheets (lamellae); at least one clearly identifiable internal vesicle not yet incorporated into the lamellae; and a limiting membrane (**Figure S2A**). Taken together with the LB segmentations, we quantified the relative abundance of mature LBs and their precursors (MVBs and CBs) in each tissue and found that healthy lung had a higher proportion of mature LBs (94% vs. 70% in tumor), whereas tumor had a higher proportion of precursors (30% vs. 6% in lung; **Figure 2D**).

We then used AT2 cell segmentations (**Figure 2E**) to determine whether these population-level differences were reflected in individual cells by counting LBs and precursors (MVBs and CBs) per cell. Cells cut off at image borders were excluded from analysis, and a roughly similar number of cells was analyzed from both tissues (lung n = 361, tumor n = 385). Per cell, the number of LBs did not differ significantly between lung (mean 7.5 ± 5.5 LBs/cell) and tumor (mean 7.9 ± 6.1 LBs/cell); however, precursors (MVBs and CBs) were significantly more numerous in tumor compared to healthy lung (p < 0.0001; **Figure 2F**). These results indicate an alteration in the LB maturation pathway in tumor cells, possibly due to a blockage in maturation or an acceleration in surfactant generation and packing into precursors. To test whether there was a spatial correlate to the increases in LB precursors in the tumor tissue, we mapped the LB and LB precursor instances back on to the segmented cell layer. We then applied a heat map and observed rare cells with high organelle counts, a smaller fraction with intermediate counts, and a larger fraction with lower counts (**Figure S2B;** yellow to green to blue, respectively). There appeared to be no discernable pattern with regard to the presence of these features near blood vessels or collapsed alveoli. We acknowledge that a 2D section samples a small fraction of the tumor volume, nevertheless, this readout suggests a spatial stochasticity of LB and LB precursor counts among cells in the tumor mass. Finally, using these same cell segmentations, we found that tumor AT2 cells occupied a greater cross-sectional area than healthy lung cells (p < 0.0001; **Figure S2C**). Together, these results point to a coordinated enlargement of tumor AT2 cells alongside an accumulation of LB precursor structures.

### FIB-SEM enables 3D investigations of LBs and LB precursors within cells

While AT enabled population-level statistics across a large number of cells, its reliance on single 2D sections limits accuracy at the individual cell level, since organelle distributions can vary within a cell. FIB-SEM addresses this limitation by allowing reconstructions of whole-cell volumes, enabling direct, unbiased measurement of organelle number and morphology in single cells. To this end, we performed FIB-SEM on sub-volumes of healthy lung and lung tumor tissue. We then segmented LBs, CBs, and MVBs in 3D from two individual cells, one from lung and one from tumor tissue, and carried out an analysis similar to the AT approach (**Figure 3A,B; Supplementary Movie 1; Supplementary Movie 2**). LBs and CBs were fully segmented (i.e. their complete boundaries were delineated), whereas MVBs (both light and dark) were approximated with spheres matching their largest dimension (**Figure 3A,B, right; Supplementary Movie 3; Supplementary Movie 4**). An AI segmentation model trained on the lung AT2 cell volume in Dragonfly 3D successfully segmented mature LBs, with some merge errors where LBs were closely packed. These errors and incomplete CB segmentations (the model struggled to segment CBs outside regions containing lipid sheets) were corrected manually. Examples of each structure type are shown in **Figure 3A, B, middle**.

**Figure 3.**
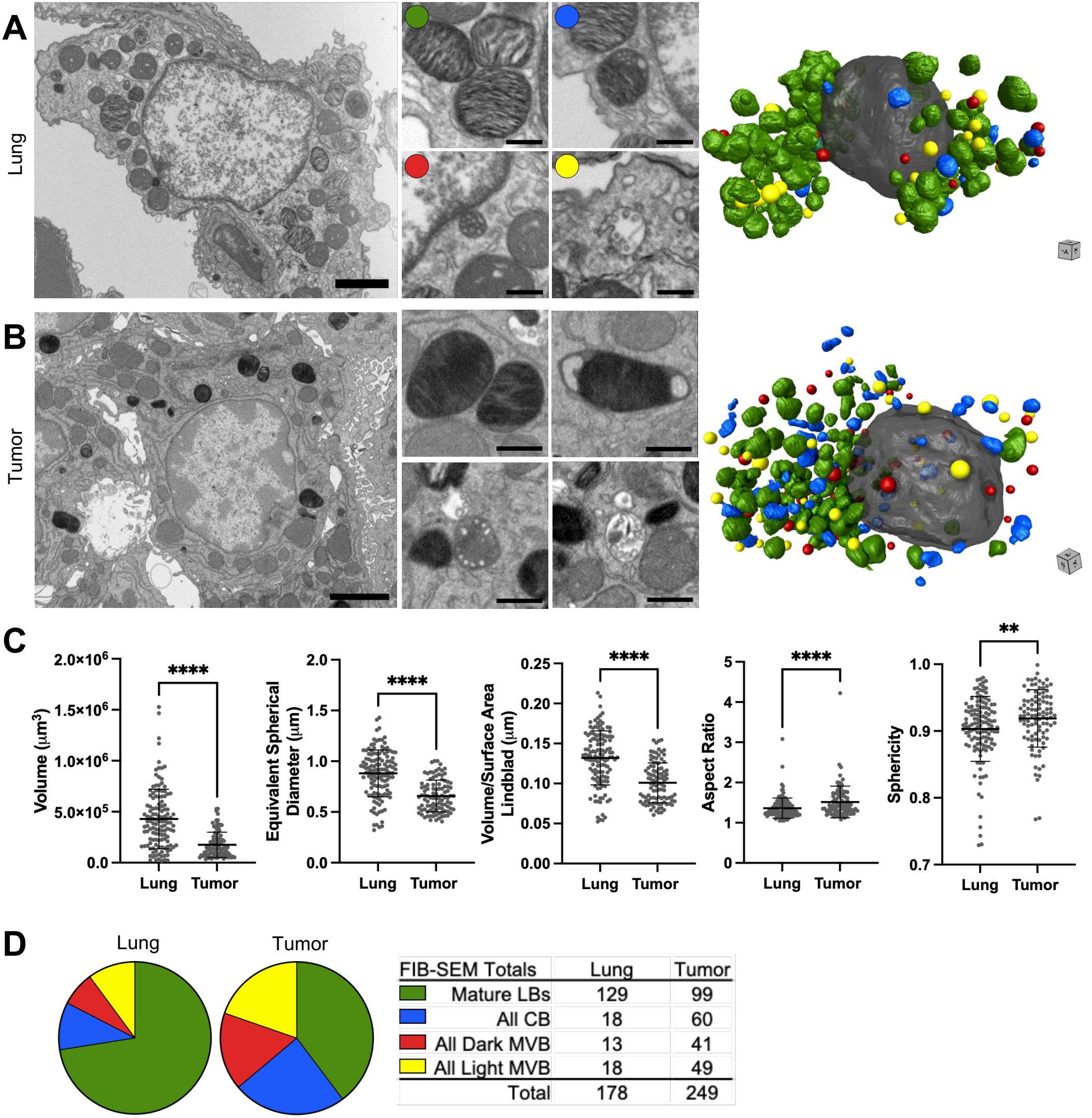
Classification and 3D morphometrics of LBs and precursors from FIB-SEM reconstructions of AT2 cells from healthy lung or tumor tissue. (A) Image slice capturing an AT2 cell in cross section from a FIB-SEM volume reconstruction of mouse lung tissue (left, scale bar: 2 µm). Zoomed in images of lamellar bodies (LBs), composite bodies (CBs) and multivesicular bodies (MVBs; dark and light) within the same cell (middle, scale bars: 500 nm). Three-dimensional distribution of LBs and CBs (segmentations: green, full LB; blue, CB; red, dark MVB; yellow, light MVB; dark gray, nucleus) throughout the cell. (B) Image slice, LB and precursors, and 3D segmentation of AT2 cell from a lung tumor. Scale bars and segmentation colors as above. (C) Selected 3D morphometric measurements of LBs in AT2 cells from healthy lung or tumor tissue. Surface area was computed using the Lindblad surface area estimator method (Lindblad, 2005). *, *p* < 0.05; **, *p* < 0.01; ***, *p* < 0.001; ****, *p* < 0.0001; n.s., not significant. (D) Count distribution of multivesicular bodies (MVBs), composite bodies (CBs), and mature LBs identified by segmentation in lung and tumor datasets.

To characterize LB morphology, we quantified 3D shape and size parameters, including volume, aspect ratio and sphericity, for all segmented LBs (lung n = 129, tumor n = 99). Quantitative morphometric analysis revealed distinct structural profiles between healthy lung and tumor LBs (**Figure 3C**). Healthy lung LBs were larger on average than tumor LBs, with significantly greater volume (2.4x) and equivalent diameter (1.3x) (**Figure 3C**), in agreement with our population-level 2D observations from AT. Consistent with this size difference, healthy lung LBs displayed a higher volume-to-surface ratio than tumor LBs (mean = 0.1320 vs. mean = 0.1009, respectively), reflecting a more volumetrically efficient geometry in which relatively less membrane surface is required per unit of enclosed volume. Lung LB 3D aspect ratio was also significantly closer to 1.0 compared to that of tumor LBs (mean = 1.36 vs. mean = 1.52, respectively), indicating a less elongated shape, again consistent with our 2D measurements. Mean sphericity was lower in healthy lung LBs, but the difference was not as significant (**Figure 3C**, **right**). Because sphericity is calculated from the object volume and the surface area, it is confounded by surface undulations (invaginations, bumps) and is not a clear analog to aspect ratio. These results indicate that lung LBs and tumor LBs are distinguished primarily by size, volumetric efficiency, and axial shape. The LB, CB, and MVB (dark and light) proportions in these two cell volumes were quantified and displayed as pie charts (**Figure 3D**). Again, the tumor cell showed a greater proportion of LB precursors, consistent with the 2D distribution observed by AT with a larger *n* (**Figure 2D**). Together, these results show that LBs from healthy a lung AT cell are significantly larger and more less elongated than those from tumor. The organelle measurements and proportions captured in 3D in whole individual cells recapitulate the population-level trends observed in large 2D images of these same samples.

### ET provides a more detailed examination of CBs and organelle connections

Given the high level of CB heterogeneity, we used electron tomography to examine their finer internal architecture and possible contacts to other organelles. This revealed three subtypes: those containing many intraluminal vesicles (**Figure 4A; Supplementary Movie 5**), those with membrane projections that may or may not contain intraluminal vesicles (**Figure 4B**; **Figure S3D; Supplementary Movie 6**), and those filled mostly with lamellar sheets but containing a few intraluminal compartments (**Figure 4C,D**; **Figure S3A,B**). ET was particularly useful for resolving the small membrane projections, which were generally too small (<50 nm) to be unambiguously identified by AT or FIB-SEM. All three subtypes were observed in both the lung and tumor AT2 cells, and CBs containing intraluminal vesicles, which stained similarly to those in dark MVBs, were the most commonly observed across samples. We also observed a light MVB docked to one of these CBs (**Figure 4C; Supplementary Movie 7**), though this was rare. To assess whether lipid lamellar sheet packing differed among CBs, we segmented a subset using Otsu thresholding and found no clear periodic structure. This lack of periodicity was also seen in mature LBs (**Figure 4D, green; Supplementary Movie 8**), suggesting possible nanoscale membrane perturbations during chemical fixation and sample preparation. Other than the docked MVB, we did not observe any striking associations or contacts between LBs or CBs and other organelles; however, infrequent associations could have been missed due to sampling limitations. Together, this tomographic survey highlights the heterogeneity of CBs in AT2 cells and identifies distinct subtypes that may represent different stages of LB formation.

**Figure 4.**
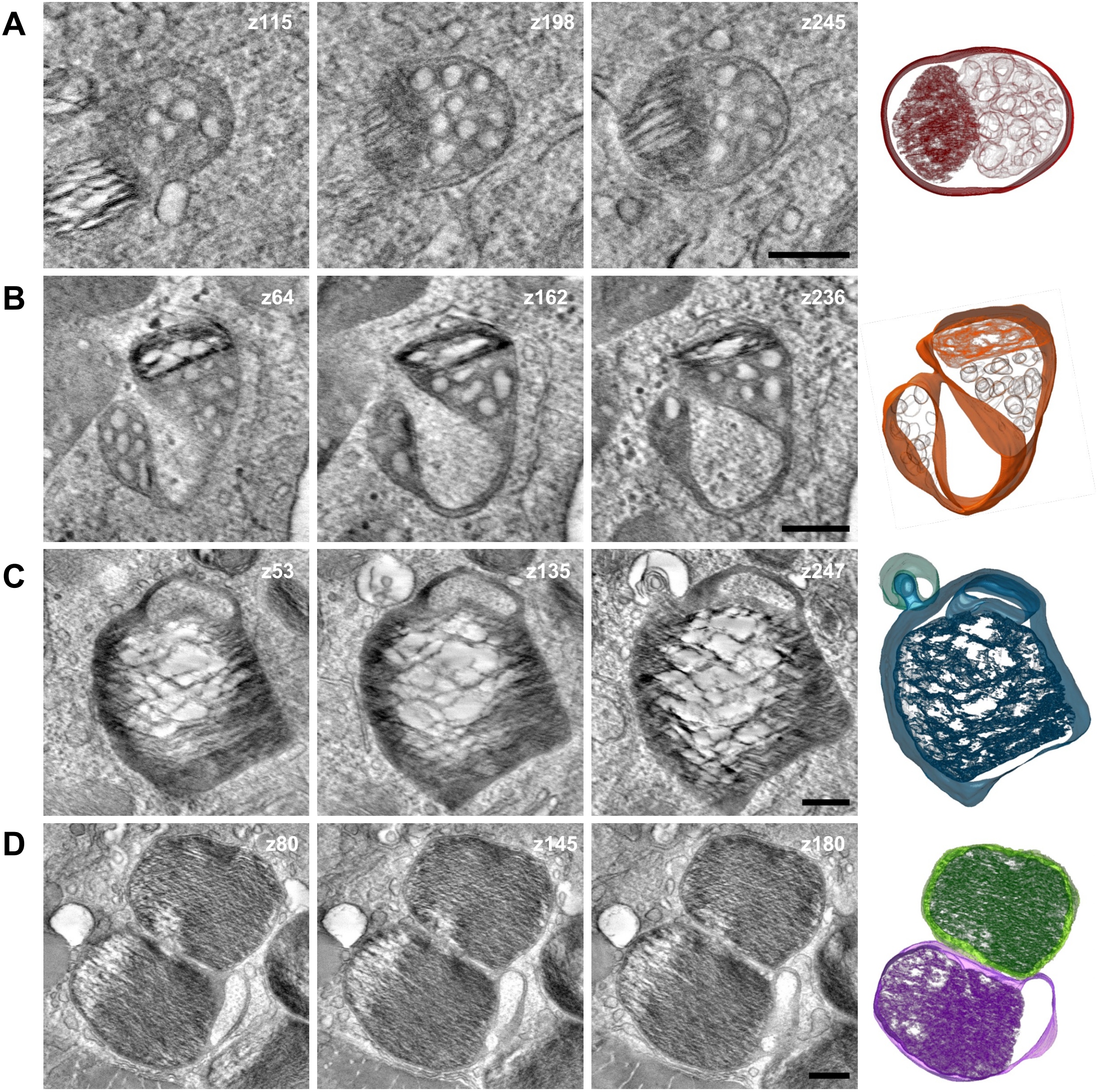
Characterization of composite body organelle structure and LB membrane contacts in mouse lung and tumors via TEM tomography. Image slices from different depths of tomograms, depicting various intermediate morphologies of composite bodies (CBs). Segmentations of CBs membranes are shown in the rightmost panel of each row. (A) CB with intra-luminal vesicles (ILVs). (B) CB with membrane projection containing ILVs. (C) CB filled predominantly with lamellar sheets and containing an intra-luminal compartment. This CB is also connected to small light MVB. (D) A CB with an intraluminal compartment(purple) opposed to a mature LB (green) that contains exclusively lamellar sheets. All scale bars are 250 nm.

## DISCUSSION

We established a multimodal vEM imaging pipeline for tumor tissue that integrates complementary techniques to provide a multiscale view of lamellar bodies (LBs) in healthy lung and tumor tissue (**Figure 1B**). To identify a sample preparation suitable for imaging subcellular organelles, such as LBs and mitochondria, across multiple vEM modalities, we evaluated three candidate protocols in mouse lung tissue (serial block-face SEM was not included in this comparison). The optimized protocol preserved ultrastructure and sample conductivity across the tested vEM platforms, produced high-quality images at multiple resolutions, and eliminated the need for post-staining. Research groups with substantial EM sample preparation needs or limited sample availability should consider protocols with broader multimodal utility rather than those optimized for TEM (or vEM) alone.

Large-area imaging by AT enabled analyses across tissue, cell, and organelle scales within a single dataset while mitigating the sampling-plane bias inherent to 2D EM approaches (Kievits et al., 2022). At the tissue level, it revealed architectural differences between lung and tumor tissue, such as a substantial increase in AT2 cell area occupancy within tumors. At the cell level, the same segmentations showed that tumor AT2 cells individually occupied a significantly greater area than healthy AT2 cells (**Figure S2C**), consistent with prior reports of cell-size dysregulation in lung adenocarcinoma (Sandlin et al., 2022). The scale of AT imaging enabled measurements across thousands of segmented structures, revealing population-level shifts in organelle proportions. Notably, per-cell analysis revealed that the mature LB count itself did not differ significantly between lung and tumor AT2 cells, even as precursor counts were significantly elevated in tumor cells (**Figure 2D**). Whether this shift reflects a block in LB maturation or an increase in surfactant production cannot be determined from ultrastructural snapshots; follow-up studies, possibly using live-cell imaging, are warranted. Nevertheless, combining large-n, large-field-of-view array tomography with deep-learning-based segmentation resolves per-cell variation in organelle classes, which bulk measurements would mask.

FIB-SEM provided a complementary whole-cell approach for 3D quantification, offering unbiased estimates of LB volumes and direct measurement of 3D shape and size parameters rather than the 2D proxies used above. Within our FIB-SEM volumes, LB limiting membranes appeared as discrete, closed structures with no observed continuity with neighboring organelles or membrane compartments, although our sampling was not designed to detect rare or transient connections. Among mature LBs, aspect ratio and sphericity were dissociated (**Figure 3C**); elongated LBs did not show correspondingly increased surface irregularity, suggesting growth along a preferred axis without surface roughening. Given the labor required for manual correction, our sample size was small, so we present these results as a proof of concept for the workflow rather than a population-level sampling strategy. Despite this limited sampling, AT (2D, large n) and FIB-SEM (3D, n = 2) independently produced consistent findings (LB size/shape differences, precursor proportions), suggesting that these phenotypes are robust to imaging modality, sampling dimensionality, and volume size: in both datasets, LBs in healthy lung were larger, more circular, and less eccentric than tumor LBs. Scaling FIB-SEM would require routine collection of larger volumes, improved model training (particularly for CBs), streamlined correction pipelines, and greater computational throughput. Together, these complementary approaches provide convergent evidence that AT2 cells from healthy lung and tumor differ systematically in LB and precursor organelle biology.

Having characterized LB morphology and abundance at the tissue, cell, and organelle levels, we used ET to probe organelle ultrastructure directly and at higher resolutions, focusing on CBs. Although our room-temperature ET lacks the near-native membrane preservation of cryo-ET (Klein et al., 2021), it provided sufficient resolution for the comparisons central to this study. The similar staining of intraluminal vesicles in CBs and dark MVBs suggests that these two organelle populations either share a common origin or lie along a direct precursor-product relationship, with dark MVBs being incorporated into the LB lumen during formation (Ochs et al., 2001; Stahlman et al., 2000; Weaver et al., 2002). The rare observation of a light MVB docked to a CB (**Figure 4C; Supplementary Movie 7**) may represent a captured fusion or cargo-transfer event, although its low frequency limits interpretability. We observed few connections between organelles beyond those expected in a crowded cytoplasm, suggesting that a shift in the equilibrium between precursor and mature LBs may not require significant reorganization of cellular machinery for energetic or translational needs.

Because manual acquisition, segmentation, and analysis of ET and FIB-SEM data limit throughput, these methods provide a limited 3D survey of LB substructure diversity rather than a quantitative, population-representative analysis. Higher-throughput tomography or correlative approaches will be needed to determine the prevalence of each CB subtype and to more rigorously test the proposed precursor relationships. Segmentation and classification remain a known bottleneck in vEM pipelines (Aswath et al., 2023; Heinrich et al., 2021); better models, larger and more varied training datasets, and distributed proofreading will accelerate large-scale analyses (Archit et al., 2025; Bhardwaj et al., 2026; Conrad and Narayan, 2023; Smith et al., 2023). A further limitation of all EM-based approaches is their static, snapshot nature, so dynamic processes such as organelle formation, fusion, or maturation must be inferred from morphological heterogeneity across a population rather than observed directly (Kukulski et al., 2012; Lum et al., 2026; Peddie et al., 2022). The docked MVB-CB event described above exemplifies this constraint: we can interpret it only as a plausible captured intermediate, not as confirmed evidence of ongoing fusion. Similarly, the proposed staging of CB subtypes at different points along a maturation trajectory relies on cross-sectional morphological inference rather than direct temporal observation. Correlative light and electron microscopy could validate these proposed relationships and clarify the temporal sequence underlying LB biogenesis (De Boer et al., 2015; Fermie et al., 2018; Loginov et al., 2022; McCafferty et al., 2024; Ronchi et al., 2021).

Our findings also highlight a broader lack of standardized measurement practices in EM-based organelle quantification. Prior literature on LB size and shape often provides minimal methodological detail, such as “the diameters of the LB-like organelles were measured using ImageJ” (Xu et al., 2023), without specifying which shape parameters were extracted, how organelle boundaries were defined, or whether measurements were 2D or 3D (Araki et al., 2021; Li et al., 2022; Zhang et al., 2011). This limits direct comparison of our findings with previously reported LB size and shape values, because differences in software, boundary-definition criteria, or dimensionality (2D vs. 3D) can meaningfully affect reported measurements independently of any true biological difference (Harwood et al., 2020; Nešić et al., 2024; Waterhouse and Squier, 1969; Wiggins et al., 2025). By explicitly defining our segmentation criteria and shape parameters, in line with recent work (Balamurugan et al., 2026), this workflow represents a step toward more standardized and reproducible reporting. We suggest that consensus criteria for organelle classification and measurement would substantially improve comparability across studies using different EM modalities. Finally, we anticipate that this multimodal imaging approach can also yield insights in other tissues with unique organelle populations or in other cancer types marked by variable organelle phenotypes. By enabling direct correlation of structures from the same samples imaged across scales, this integrative approach reduces the risk of organelle misidentification and supports both quantitative and qualitative analysis of tissue architecture. Collectively, these findings advance the methodological framework for vEM studies of tumor microarchitecture and organelle biology.

## MATERIALS AND METHODS

### Animal treatment

KrasLA2 mice, which carry a latently activated KrasG12D allele that spontaneously develops lung tumors via somatic recombination, were raised until 16-weeks. Littermates negative for the KrasLA2 mutation served as non-tumor control. All mice were maintained on a specific pathogen-free background, and all animal experiments were performed in accordance with NIH Animal Care and Use Committee-approved guidelines (NIH/CCBB-024).

### EM sample preparation

Tissue pieces of lungs or visible lung tumors were excised from 16-week-old KrasLA2/+ and KrasLA2/- (control) littermates. Tissues were further cut into ∼1 mm cubes and fixed with Karnovsky’s fixative (4% formaldehyde and 2% glutaraldehyde in 0.1 M sodium cacodylate buffer). Tissues were then processed using three different EM preparation protocols detailed below.

### TEM sample preparation (Os/UA)

Tissue pieces were post-fixed in 1% OsO_4_ in 0.1 M sodium cacodylate for 1 hr at RT, rinsed in 0.1 M sodium cacodylate, washed in 4°C acetate buffer (0.1 M, pH 4.2), and stained with 0.5% uranyl acetate (UA) in 0.1 M acetate buffer for 1 hr at RT. Tissues were washed in 0.1 M acetate buffer three times and dehydrated through a graded ethanol series ([35%, 50%, 70%, 95%] x 2, and 100% x 3; 10 minutes each). Samples were infiltrated with increasing polybed resin concentrations (Polysciences, Inc.) mixed with ethanol. Tissues were finally embedded in 100% resin and polymerized at 60°C for 24 hours.

### redOs/UA

Tissue pieces were post-fixed in 2% OsO_4_ and 1.5% potassium ferricyanide in 0.1 M sodium cacodylate for 1 hr at RT, rinsed with ddH_2_O five times, and stained with 1% UA overnight at 4°C. After ddH_2_O washing, tissues were treated with lead aspartate (20 mM lead nitrate and 30 mM aspartic acid in ddH_2_O) at 60°C for 30 minutes, rinsed five times in ddH_2_O, and dehydrated through a graded ethanol series (35%, 50%, 70%, 95%, and 100% x 3; 10 minutes each). Samples were further dehydrated in propylene oxide (PO; 100% x 3 for 10 minutes each), then infiltrated with increasing polybed resin concentrations mixed with PO. Finally, tissues were embedded in 100% resin and polymerized at 65°C for 48 hours.

### redOs/PG/UA

For the extended preparation, tissue pieces were post-fixed in 2% OsO_4_ and 1.5% potassium ferricyanide in 0.1 M sodium cacodylate for 1 hr at RT, incubated in 320 mM pyrogallol in ddH_2_O for 30 min at RT, then incubated in 2% OsO_4_ in ddH_2_O for 1 hr at RT. There were rinses with 0.1 M sodium cacodylate between every reagent change (5 × 10 min. each), except right after 2% OsO_4_ staining which was done with ddH_2_O. Samples were stained with 1% UA overnight. Subsequent processing followed the redOs/UA protocol above.

### Array tomography

Tissue resin blocks were ultramicrotome (Leica) sectioned (100 nm) and collected on glow-discharged ITO-coverslips. The coverslips were mounted onto 4-inch type-p silicon wafers with copper tape. Coverslips affixed to silicon wafers were placed onto a 4-inch stage-decel holder within a Zeiss GeminiSEM 450 and initial coverslip mapping was done at 3,000 nm pixel resolution using the Atlas 5 Array Tomography software (Fibics). Individual sections were imaged at 150 nm pixel resolution and used to identify large areas of tissue for collection. Large array tomography images were generated by using the tiling function of Atlas 5 at 10 nm pixel resolution using a four-quadrant backscatter detector (aBSD, Zeiss). Image tile contrast was inverted and tiles stitched into a single image mosaic in Atlas 5 by aligning image overlaps.

### Focused ion-beam scanning electron microscopy (FIB-SEM)

Resin-embedded specimens were mounted on metal stubs, coated with silver paint, and covered with a ∼10 nm carbon layer prior to imaging in the Crossbeam 550 microscope (Zeiss). Regions of interest were identified by SEM at a 1.5 kV accelerating voltage and a 1.1 nA beam current. FIB preparation followed the ATLAS3D workflow (Fibics). A 1 μm platinum protective layer was first deposited over selected areas, after which tracking and autofocus lines were milled into the platinum surface, and subsequently coated with carbon. A coarse trench was milled with a 30 nA gallium ion beam to expose the selected area from the side. SEM images were collected at 1.5 kV accelerating voltage and 1.1 nA beam current, with 4 or 5 nm pixel size, 8 or 10 nm slice thickness, and an in-column EsB detector grid voltage of 790 V. Image stacks were aligned, inverted, and binned to yield 8 or 10 nm isotropic voxel volumes (Baena et al., 2021).

### Transmission electron microscopy (TEM) and tomography (ET)

Tissue resin blocks were sectioned on an ultramicrotome (Leica) in 200 - 300 nm section thicknesses and collected on glow discharged formvar-coated copper slot grids (2 x 1 mm slot). A 120 kV Talos L120C TEM equipped with a Ceta 16M CCD camera (Thermo Fisher Scientific) was used to collect TEM images or tilt series for tomographic reconstructions. Tilt series were recorded using SerialEM (Mastronarde, 2005) software at a magnification corresponding to a pixel size of 0.76 nm with 1-degree tilt increments over an angular range of ±60° by using a Fischione Model 2020 advanced tomography holder. Tomogram reconstructions were done in Etomo in the IMOD software package, version 4.11.18 (Mastronarde and Held, 2017), utilizing patch tracking and weighted back-projection with the SIRT-like filter. Quicktime was used to generate tomogram movies.

### Segmentation and analysis of AT data

The napari plugin empanada-napari (version 1.2) was used to create a segmentation model for LBs (Conrad and Narayan, 2023). Errors in the LB model predictions were corrected manually in empanada-napari. The “create tiles” module was used to generate smaller image tiles for correction to reduce the time needed for manual correction. The “merge tiles” empanada module was used after corrections were complete to reassemble both the image tiles and LB segmentations into a final large image. All AT2 plasma membranes were segmented manually. In the case of the lung datasets, the AT2 plasma membrane segmentations were used to create an image mask so that the LB model would only be ran on those cells and minimize the amount of computation time and manual segmentation cleanup required. LB quantitative measurements were obtained with the napari clusters-plotter plugin, which utilizes regions props from scikit-image (Zigutye et al., 2023). Per cell counts of LBs, CBs, and MVBs (light and dark) were done with in-house python scripts created using Claude AI with either two label tif files or one label tif file and one points layer tif file from napari.

### Segmentation and analysis of FIB-SEM data

FIB-SEM image volumes were imported into Dragonfly 3D (Version 2025.1, Object Research Systems, Comet Group). LB image segmentation was completed using a 2.5D U-Net trained within Dragonfly. Briefly, image patches from the lung cell volume were manually segmented into two classes (LBs and background). The initial model used 14 image patches on a deep learning model that had a depth of 5, initial filter count of 64, patch size 64 x 64 x 3, stride ratio 0.25, and a batch size of 64. A dataset augmentation factor of 10 was used. Some augmentations employed were flip horizontally and vertically, rotate 180 degrees, zoom 0.90 and 1.10, and shear 2. The U-Net trained for 100 epochs. The trained model was applied to the lung and tumor AT2 cell volumes to yield 3D LB segmentations. The “Process Islands” tool was used to filter out small false positive segmented voxels. A 6-connected 3D connected components was run to create a “multi-ROI” where each individual LB had a unique label identifier. Labels that had more than one LB were cleaned up manually. Measurements of 3D LB segmentations were completed through the “Compute Measurements” option in Dragonfly.

### Segmentation of ET data

Reconstructed tomograms from both lung and tumor samples were loaded into Dragonfly. Lipid sheets within selected intermediate morphology lamellar bodies or composite bodies (CB) were segmented using the local Otsu brush tool. Selected CB outer and inner membranes were segmented manually using the brush tool without thresholding or the segment anything module. Final segmentations were smoothed with the Dragonfly morphological operations.

### Statistics

Unless otherwise stated, statistical comparisons between the lung and tumor groups were performed using the Mann-Whitney U test (unpaired, nonparametric), an alternative to the unpaired Student’s t-test, using GraphPad Prism (version 11.0.2). Graphs were created using GraphPad.

## ACKNOWLEDGMENTS

This project has been funded in whole or in part with Federal funds from the National Cancer Institute, National Institutes of Health, under Contract No. 75N91019D00024. The content of this publication does not necessarily reflect the views or policies of the Department of Health and Human Services, nor does mention of trade names, commercial products, or organizations imply endorsement by the U.S. Government.

