## Supplemental Tables 1 and 2 for "Volume EM imaging across tissue, cellular, and sub-cellular scales reveals differences in lamellar body ultrastructure between normal and neoplastic mouse lung"

| Sample preparation | Mitochondrial cristae visibility | LB membrane preservation | ER visibility | Heterochromatin visibility | FIB-SEM sensitivity |
| --- | --- | --- | --- | --- | --- |
| Os/UA | +++++ | ++ | +++ | +++++ | Yes |
| redOs/PG/Os | +++ | +++ | ++++ | +++++ | No |
| redOs/UA | ++++ | ++++ | ++++ | +++++ | No |

**Table S1:** Sample preparation scoring by TEM, ranging from + to +++++. FIB-SEM sensitivity includes sample charging and damage from ion and electron beams.

| Dataset | Image area ($px^2$) | Image area ($µm^2$) | Total AT2 area ($px^2$) | Total AT2 area ($µm^2$) | AT2 percent area occupancy |
| --- | --- | --- | --- | --- | --- |
| Lung_n1 | 54867 x 34859 = 1,912,608,753 | 191,260.8753 | 47410740 | 4741.074 | 2.4789% |
| Lung_n2 | 49526 x 35942 = 1,780,063,492 | 178,006.3492 | 40797175 | 4079.7175 | 2.2919% |
| Lung_n3 | 50761 x 35533 = 1,803,690,613 | 180,369.0613 | 47721310 | 4772.131 | 2.6458% |
| Tumor_n1 | 19392 x 15072 = 292,276,224 | 29,227.6224 | 160814353 | 16081.435 | 55.0214% |
| Tumor_n2 | 10000 x 10000 = 100,000,000 | 10,000.0000 | 63420640 | 6342.064 | 63.4206% |

**Table S2:** Total and percentage area of large-area array tomography image occupied by AT2 cells.
