## Supplementary Figures 1-3 for "Volume EM imaging across tissue, cellular, and sub-cellular scales reveals differences in lamellar body ultrastructure between normal and neoplastic mouse lung"

### Figure S1

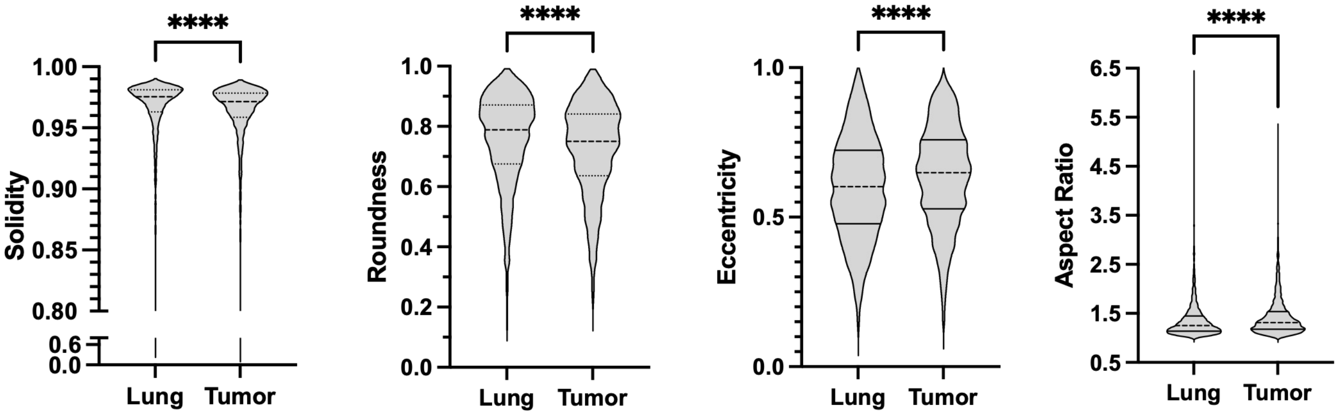


Figure S1. Additional morphological measures of LBs from array tomography.

### Figure S2

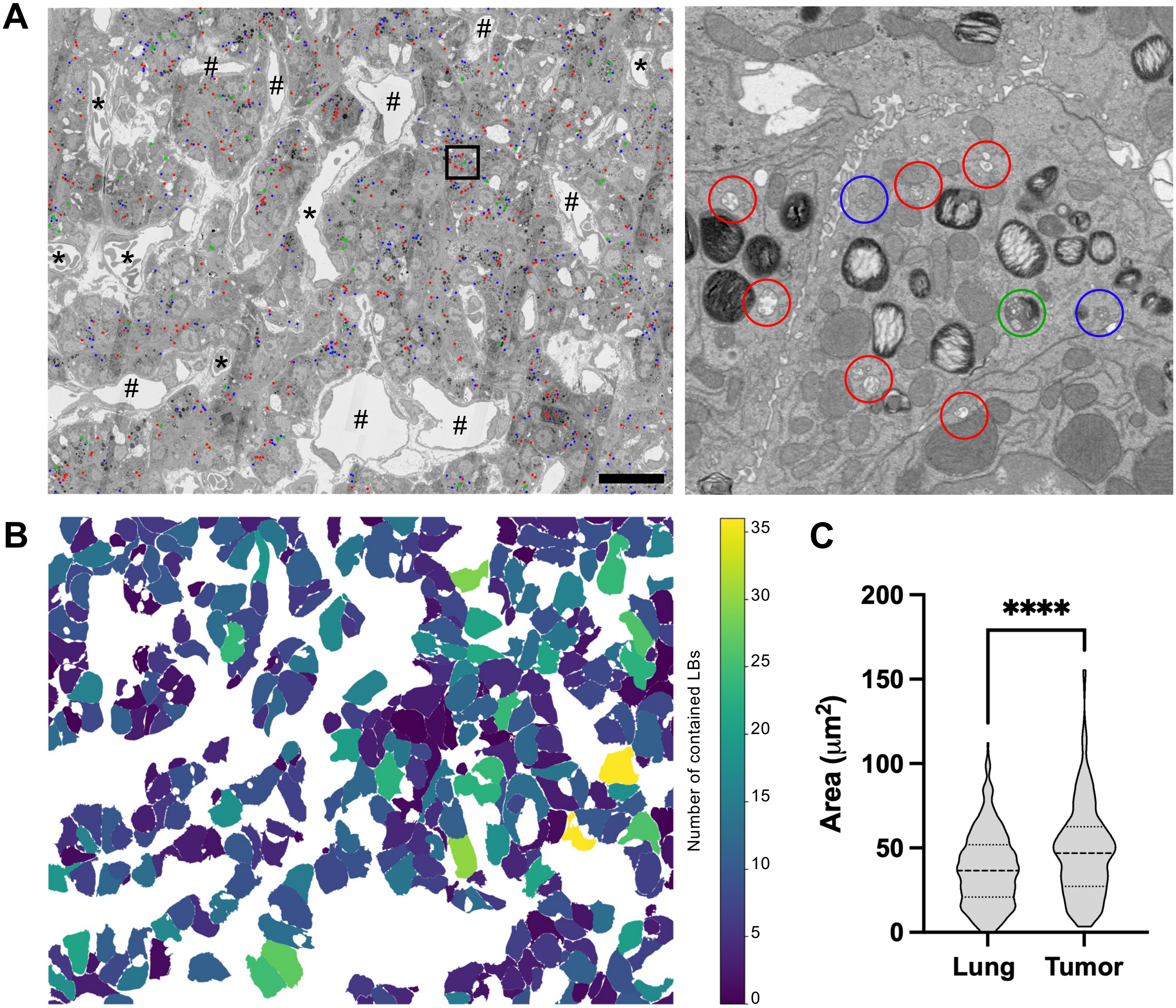


Figure S2. Spatial classification and characterization of lung tumor MVBs and CBs.

A. Large area array tomography image of lung tumor, with multivesicular bodies (MVBs) and composite bodies (CBs) circled (left; scale bar: 20 μm; blood vessels [*] and alveoli [#]). Right, zoomed in image showing light MVBs (red circles), dark MVBs (blue), and a CB (green).

B. Heatmap of LB count per AT-2 cell in the tissue region shown in A.

C. Comparison of cell area between lung and tumor AT-2 cells. Partial cells at the image borders were not included.

### Figure S3

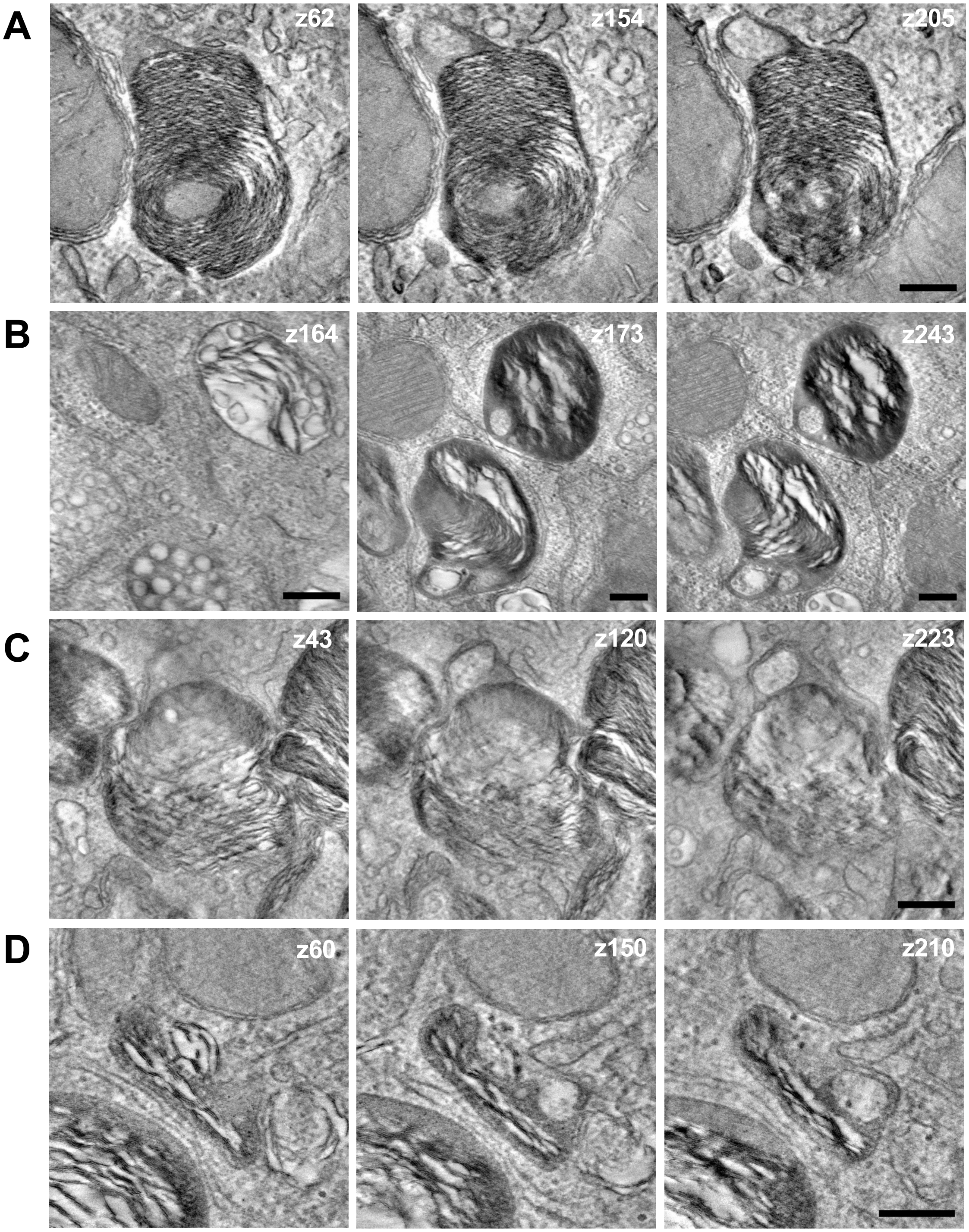


Figure S3. Additional tomogram image slices of composite bodies (CBs) from both lung and lung tumor AT2 cells. Fully matured lamellar bodies (LBs) and multi-vesicular bodies (MVBs) can also be observed.

A. CB mostly filled with lamellar sheets that contains an intra-luminal compartment.

B. Cell area containing CB with intra-luminal vesicles as well as MVBs (both light and dark).

C. Additional CB with an intra-luminal compartment very close to a nearby LB.

D. CB with membrane projections with some lamellar sheets.

All scale bars 250 nm.
